# Engineered affinex binders for Ebola detection and their application in a rapid Ebola diagnostic test

**DOI:** 10.64898/2026.12.21.775733

**Authors:** Aleksandra Drelich, Huan Jia, Yuzhou Yang, Yaw Bia Tan, Junki Maruyama, Shavit Clein, Angela Culler, Patthara Kongsuphol, Slobodan Paessler

## Abstract

Ebola virus disease outbreaks, caused by multiple pathogenic ebolavirus species, require rapid point-of-care diagnostics to support timely triage, surveillance and containment in resource-limited settings. Current rapid diagnostic tests (RDTs) rely on antibodies, whose limited sensitivity and poor thermostability hinder reliable field deployment. Here we address this gap with thermostable engineered Affinex binders that can be used as an antibody alternative for detecting the conserved biomarker VP40 across ebolavirus species. The selected matched pair Affinex binders bound VP40 with sub-nanomolar affinity and outperformed antibody in a thermostability test. In plate-based assays, limits of detection (LoDs) of 0.076 nM (2.59 ng/mL) and 0.68 nM (23 ng/mL) were observed in for 5% BSA and whole blood samples, respectively. Using cultured virus, the binder pair detected VP40 across all four ebolavirus species that cause disease in humans (EBOV, SUDV, BDBV, and TAFV). The binders were integrated into a cellulose-based RDT, supporting the feasibility of a robust, pan-ebolavirus point-of-care diagnostic.

## Introduction

Ebola disease (EVD) is a severe, life-threatening illness caused by orthoebolaviruses, with case fatality rates of up to 90% [1]. Of the six known ebolaviruses, four are pathogenic to humans, namely Zaire ebolavirus (EBOV), Sudan virus (SUDV), Taï Forest virus (TAFV) and Bundibugyo virus (BDBV), whereas two, Reston virus (RESTV) and Bombali virus (BOMV), have not been reported to cause clinical illness in humans. Although EBOV and SUDV have historically been responsible for most outbreaks, the ongoing 2026 outbreak, which began in May, is caused by BDBV. As of November 2026, more than 10,000 confirmed cases and more than 5,000 deaths had been reported [2], making it the second-largest Ebola outbreak on record, with case numbers still rising. The multiplicity of pathogenic species, combined with the high lethality of EVD, makes pan-ebolavirus detection critical for accurate diagnosis and effective outbreak control. Outbreaks are concentrated in Africa, in regions frequently affected by armed conflict and limited healthcare infrastructure. These conditions compound the difficulty of disease control and create a pressing need for point-of-care (PoC) rapid diagnostic tests (RDTs) for Ebola that can support surveillance and containment in resource-limited settings.

An effective antigen target for PoC detection must be present at high concentration and ideally conserved across outbreak-causing species, so that a single test can detect all pathogenic species. The 40 kDa viral matrix protein (VP40) satisfies both requirements. VP40 is among the most abundantly expressed proteins of ebolaviruses and is highly conserved across the genus [3,4]. Over the Asn31–Lys326 region used in this study, VP40 shares ∼75% identical residues among the four human-pathogenic species (EBOV, SUDV, BDBV and TAFV; 79– 91% pairwise identity) and ∼68% identity across all six ebolaviruses (**S1 Fig**). These properties make VP40 an attractive target for pan-ebolavirus detection and a commonly used biomarker in rapid Ebola tests [4]. Despite this advantage, VP40-based and other biomarker-based rapid Ebola tests lack both sensitivity and stability: sensitivities as low as 54% have been reported in whole blood, the sample type preferred for RDTs [4–6], and stability is limited to 120 days at 45 °C, a temperature commonly reached during ambient transport and at testing sites [7]. A principal cause of this underperformance is the use of antibodies as the detection reagent. Suboptimal clonal selection yields antibodies of low binding affinity, which in turn limits assay sensitivity. Antibodies are also prone to denaturation at high temperature, which in turn limits the shelf life of the test.

Here we report novel thermostable engineered Affinex binders that can replace antibodies for the detection of VP40 across ebolavirus species and that can be applied in a robust pan-ebolavirus RDT.

## Materials and Methods

### Materials

All chemicals were of analytical grade and were purchased from Merck/Sigma-Aldrich (Singapore) unless otherwise stated. Molecular cloning and bacterial culture used LB broth powder (BioBasic, SD7002G), LB agar powder (BioBasic, SD7003), kanamycin monosulfate (GoldBio, K-120-10), chloramphenicol (GoldBio, C-105-5) and IPTG (BioBasic, IB0168). The VP40 expression construct was synthesized in the pET28b backbone (GenScript, Singapore). Materials used for protein purification were HisPur Ni-NTA resin (Thermo Fisher Scientific, 88222), lysis buffer supplemented with EDTA-free protease-inhibitor cocktail (MedChemExpress, HY-K0011) and imidazole (Sigma-Aldrich, 792527). D-biotin for *in vivo* biotinylation of the reporter construct was from BioBasic (BB0078), and biotinylated protein was affinity-purified on Pierce monomeric avidin agarose (Thermo Fisher Scientific, 20267). Proteins were resolved on SurePAGE Bis-Tris 4–20% gels (GenScript, M00657), stained with InstantBlue Coomassie stain (Abcam, ab119211), and concentrated and buffer-exchanged into storage buffer with Vivaspin concentrators (Sartorius). Bio-layer interferometry used streptavidin biosensors (Gator Bio, 160002) and the thermal shift assay used SYPRO Orange (Thermo Fisher Scientific, S6650). The plate-based assays were performed using bovine serum albumin (Sigma-Aldrich, A9647), human plasma (Sigma-Aldrich, P9523), single-donor whole blood (Innovative Research, IWB1K2E10ML), Tween 20 (Sigma-Aldrich, 93773), Pierce High Sensitivity streptavidin–HRP (Thermo Fisher Scientific, 21130), TMB substrate (Sigma-Aldrich, T8665) and streptavidin (SA)-Luminicell-670 dot (Luminicell, Singapore; custom conjugation), in 96-well Microwell™ MaxiSorp™ flat-bottom plates (Sigma-Aldrich, M5785). The anti-VP40 polyclonal IgG comparator was an anti-Ebola virus VP40 (Sudan, strain Gulu) polyclonal antibody (Invitrogen/Thermo Fisher Scientific, PA5-81840), and the off-target antigen *Plasmodium* lactate dehydrogenase (pLDH) was purchased from SinoBiological (40303-N08E). The rapid test was fabricated using Whatman Grade 2 chromatography paper and GB005 blotting paper (Cytiva/GE Healthcare), SureWick® glass fiber pads GFDX (Merck Millipore), adhesive transfer tape (3M, 467MP), and generic-brand polycarbonate sheet, black polyethylene terephthalate (PET) sheet and transparent adhesive tape. The rapid test was performed using human serum albumin (Sigma-Aldrich, A1653) and a proprietary wash solution (Thrixen).

## Methods

### Engineered Affinex binder screening

Affinex binders were selected from the reduced-charge Sso7d (rcSso7d) naïve yeast-surface-display library (∼1.4 × 10⁹ variants) using the RAPIDS workflow, as previously described [8–13]. In brief, the library was first enriched against recombinant EBOV VP40 by magnetic-bead sorting (MBS), followed by successive rounds of fluorescence-activated cell sorting (FACS) with decreasing antigen concentration to enrich high-affinity clones. A complementary, matched second binder was then selected by challenging the library with recombinant VP40 pre-saturated with the first binder, ensuring that the two binders recognized non-overlapping epitopes suitable for a sandwich assay format in downstream applications. Candidate clones were ranked by flow-cytometric titration, and the pair showing the highest apparent affinity and pair compatibility was selected. The selected Affinex binders were reformatted into three constructs: (1) for affinity characterization, biotinylatable reporter constructs linking the Affinex.VP40 binders (Af.VP40-E01 and Af.VP40-E02) to a maltose-binding protein spacer and a biotin acceptor peptide (BAMBP), giving BAMBP-Af.VP40-E01 and BAMBP-Af.VP40-E02; (2) for assay construction, a cellulose-binding-domain capture construct (CBD-Af.VP40-E01); and (3) a bifunctional reporter construct (2SA-Af.VP40-E02).

### Protein expression and purification

All Affinex.VP40 binder constructs and the Affinex control binder 2SA-CBD were cloned in *Escherichia coli* Top10 and expressed in the Rosetta strain. Zaire ebolavirus (strain H.sapiens-wt/GIN/2014/Kissidougou-C15) VP40 (accession no. AHX24648.1), residues Asn31 to Lys326, was codon-optimized for expression in *E. coli* and inserted into the pET28b expression vector (GenScript Biotech Pte. Ltd., Singapore).

Plasmids were transformed into *E. coli* Rosetta for expression. Single colonies were inoculated into LB supplemented with 50 µg mL^−1^ kanamycin and 34 µg mL^−1^ chloramphenicol, grown overnight at 37 °C and expanded in LB until the OD₆₀₀ reached 0.6–0.9. Expression was induced with 0.5 mM IPTG and cultures were grown for 16–20 h at 16 °C. For the biotinylatable reporter constructs, 0.2 mM D-biotin was added together with IPTG to enable *in vivo* biotinylation. Cells were harvested by centrifugation, resuspended in lysis buffer (50 mM Tris-HCl, 300 mM NaCl, pH 7.4, with protease-inhibitor cocktail) and lysed by sonication. Clarified lysate (20,000 g, 30–45 min) was purified over HisPur Ni-NTA resin, washed with increasing imidazole concentrations and eluted in 300 mM imidazole. Fractions were assessed by SDS-PAGE (SurePAGE), and pure protein was concentrated, buffer-exchanged into PBS (Vivaspin) and stored at −80 °C. Biotinylated reporter proteins were further purified by monomeric avidin affinity chromatography. All recombinant proteins used in this study are shown in **S2 Fig**.

### Affinex binder characterization – Bio-layer interferometry (BLI)

Binding kinetics were measured by bio-layer interferometry (BLI) on a Gator Prime system (Gator Bio) at 30 °C in kinetics buffer (PBS, 0.02% Tween-20, 0.1% BSA). Biotinylated BAMBP-Af.VP40-E01 and BAMBP-Af.VP40-E02 were immobilized on streptavidin (SA) biosensors, and association and dissociation were recorded against a three-fold dilution series of recombinant EBOV VP40 (2.46–240 nM). Reference-subtracted sensorgrams were globally fitted to a 1:1 binding model to obtain k_on_, k_off_ and K_d_.

### Affinex binder characterization – Thermal shift assay

Thermal stability was determined by thermal shift assay (TSA). Protein (0.30 mg mL⁻¹ for the VP40 Affinex binder constructs and the lysozyme reference; 0.15 mg mL⁻¹ for the anti-VP40 polyclonal IgG) in PBS was mixed with SYPRO Orange and heated from 25 to 99 °C at 1.2°C/min on a QuantStudio 3 Real-Time PCR instrument (Thermo Fisher Scientific), using the VIC filter for excitation and emission. Melting temperatures (T_m_) were taken as the peak of the first-derivative (dF/dT) curve and are reported as the mean ± SD of three replicates.

### Affinex binder characterization – Plate-based assay

Binder reactivity against VP40 was confirmed in a plate-based assay using the Affinex.VP40 capture and reporter binders. Microwell plates were coated with the capture binder CBD-Af.VP40-E01 at 1 µM (100 µL per well) overnight at 4 °C. Plates were blocked with 5% skim milk (Anlene) in 1× PBS for 1 hour at ambient temperature and then probed with a three-fold dilution series of recombinant EBOV VP40 (0.076–500 nM) or with the off-target antigen *Plasmodium* lactate dehydrogenase (pLDH) at 500 nM. Antigen incubation was carried out at ambient temperature for 1 hour for VP40 spiked into 5% BSA and for 2 hours for VP40 spiked into reconstituted human plasma or into whole blood. The reporter binder 2SA-Af.VP40-E02 (500 nM) was then incubated for 1 hour at ambient temperature. For 5% BSA and human plasma samples, the signal was detected with streptavidin–HRP and TMB (OD_450_) on a Spark multimode microplate reader (Tecan). For whole blood samples, the signal was detected with SA-Luminicell-670 dot on the same reader.

### Ebolavirus culture

The following isolates were obtained from the virus collection of Dr Thomas G. Ksiazek at the University of Texas Medical Branch (UTMB): Zaire ebolavirus (Ebola virus/H.sapiens-tc/COD/1995/Kikwit-9510621), Sudan virus (Ebola virus/H.sapiens-tc/UG/2000/Gulu-200011676), Taï Forest virus (Ebola virus/H.sapiens-tc/CIV/1994/Taï Forest-CDC807212) and Bundibugyo virus (Ebola virus/H.sapiens-tc/UG/2007/Bundibugyo-200706291). Virus stocks were passaged twice in Vero E6 cells. Cell culture supernatants were clarified by centrifugation at 1,500 × g for 10 minutes to remove cellular debris, aliquoted and stored at −80 °C. Viral titers were determined by conventional plaque assay.

All work involving infectious viruses was conducted in the Biosafety Level 4 (BSL-4) laboratory at the Galveston National Laboratory (GNL), UTMB, in accordance with institutional biosafety procedures and applicable Federal Select Agent Program requirements.

### Enzyme-linked absorbent assay for cultured Ebola virus

Plates were coated with 2.766 µg Affinex.VP40 capture binder (CBD-Af.VP40-E01) per well and incubated overnight at 4 °C. Plates were then blocked with 5% skim milk in PBST (0.1% Tween-20 in PBS) for 1 hour at room temperature. Virus-infected cell culture supernatants were serially diluted in assay diluent (5% BSA in PBS), with or without 1% Tergitol-type NP-40 detergent, and added to the plates (100 µL per well), followed by overnight incubation at 4°C. Recombinant Ebola virus VP40 antigen, serially diluted three-fold, was used to generate the standard curve.

After this incubation, 100 µL of 500 nM reporting reagent (2SA-Af.VP40-E02) was added to each well and incubated for 1 hour at room temperature. Streptavidin–HRP diluted in assay diluent was then added and incubated for 30 minutes. The reaction was developed with TMB substrate and stopped with 2 M H₂SO₄. Absorbance was measured at 450 nm, with reference wavelength correction at 630 nm, on a Cytation 5 multimode microplate reader (BioTek Instruments, Winooski, VT, USA). VP40 concentrations in culture supernatants were determined by interpolation from the recombinant VP40 standard curve.

### Construction and preparation of the cellulose-based Ebola rapid test (RDT)

The cellulose-based Ebola RDT was developed by Thrixen Pte Ltd (Singapore). Whatman Grade 2 cellulose paper was die-cut to form a test substrate consisting of a test channel (1 mm × 9 mm) connected to a waste pad (5 mm × 8 mm) (**S3A Figure**). The substrate was blocked with 5% (w/v) BSA in PBS and dried in a 37 °C oven for 1 hour. CBD-Af.VP40-E01 was spotted (0.5 µL of 40 µM; 20 pmol) at the midpoint of the test channel to form the test zone. The control protein 2SA-CBD, a CBD fused to two units of Af.streptavidin [14] (0.2 µL of 40 µM; 8 pmol), was spotted at the distal end of the test channel, adjacent to the waste pad, to form the control zone.

For assembly (**S3**), the test substrate was mounted on GB005 blotting paper. The test channel was secured onto adhesive tape, while the waste pad was placed in direct contact with the blotting paper, with its distal end folded to ensure firm contact. Polycarbonate sheet spacers, each laminated with adhesive tape, were positioned on either side of the test substrate. A glass fiber pad (3 mm diameter) with a short neck (1 mm × 1.5 mm) was placed over the proximal end of the test channel to serve as the sample loading pad. The cassette was then sealed with a transparent adhesive cover.

### Cellulose-based RDT

A 20 µL sample was mixed with reagent A (containing the bifunctional Affinex.VP40 reporter and SA-Luminicell670 dot as the signal molecule) and incubated for 150 seconds. The mixture was applied to the loading port and incubated for a further 150 seconds, followed by 60 µL of wash solution. The cassette was then imaged and analyzed with the Thrixen RDT reader. Each test condition was run in at least six replicate channels.

In brief, cassettes were imaged under UV excitation across multiple exposures using an 8-bit monochrome 2592 × 1944 px CMOS camera (Allied Vision 1800U-500M; Edmund Optics). All analyses were performed on the 10 ms frames, in which no pixel reached saturation. Signal was quantified by extracting the signal intensity along the length of the test channel as the mean pixel value per image row. A local baseline was taken as the mean profile value over two bands of bare stem flanking the test spot, and background-corrected signals were calculated as the within-window profile maximum minus this baseline, for both the test spot and the control spot. Channels were excluded if the test spot contained saturated pixels, if the control signal fell below the run acceptance threshold, or if either peak occurred at a window boundary, indicating misregistration. Detection in each channel was assessed against the blank mean + 3 SD.

Statistical analysis was performed in GraphPad Prism 11. Background-corrected test signals at each VP40 concentration were compared with the 0 nM control using Brown-Forsythe and Welch ANOVA tests, which do not assume equal group variances, with Dunnett’s T3 test for multiple comparisons. Data are presented as mean ± SD, and differences with p < 0.05 were considered statistically significant.

## Results

### Affinex.VP40 binder performance

#### Binding affinity and kinetics

A matched pair of anti-VP40 Affinex binders was screened from the rcSso7d yeast-display library and reformatted into several constructs for different functions, namely capture, reporting and affinity characterization. For affinity characterization, biotinylated constructs were used in bio-layer interferometry (BLI). To ensure that the biotin was accessible to the BLI streptavidin probe, maltose-binding protein (MBP) was inserted between the Affinex binder and the biotinylation site to form the BAMBP constructs [12], designated BAMBP-Af.VP40-E01 and BAMBP-Af.VP40-E02. Binding kinetics were measured across a range of recombinant EBOV VP40 concentrations. Both binders bound with high affinity, with equilibrium dissociation constants (K_d_) in the sub-nanomolar range: 2.68 × 10⁻¹⁰ M for Af.VP40-E01 and 6.91 × 10⁻¹⁰ M for Af.VP40-E02 (**Fig 1**). Dissociation was below the detection limit of the instrument (k_off_ < 1 × 10⁻⁵ s⁻¹) for both binders, indicating stable, essentially irreversible complex formation.

**Fig 1.**
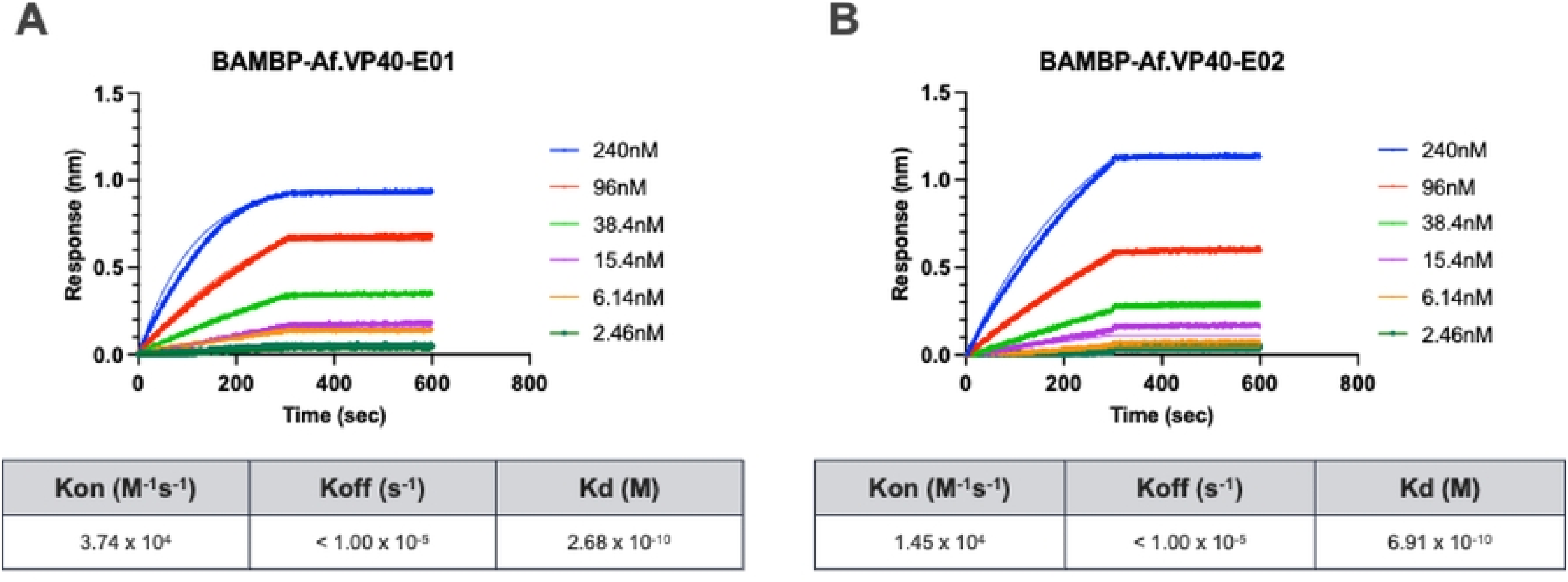
Bio-layer interferometry (BLI) characterization of the Affinex.VP40 binders. Association and dissociation sensorgrams for the two selected binders (**A, B**) against a three-fold dilution series of recombinant EBOV VP40 (2.46–240 nM). Colored traces are the measured response; overlaid thin lines are the 1:1 global fit. Fitted on-rate (k_on_), off-rate (k_off_) and equilibrium dissociation constant (K_d_) are tabulated below each panel.

#### Thermostability

To assess the stability of the Affinex binders and their suitability for RDT use, a thermal shift assay (TSA) was performed. The Affinex binders were designed to be integrated into a cellulose-based RDT. The capture binder (Af.VP40-E01) was fused to a cellulose-binding domain (CBD) to aid immobilization, giving CBD-Af.VP40-E01. The reporter binder (Af.VP40-E02) was designed to complex with a streptavidin (SA)-tagged reporter such as a nanoparticle or a fluorophore. However, direct biotinylation of the Affinex binder gave limited SA accessibility [12], and the BAMBP constructs used for affinity characterization were unsuitable for the RDT owing to their instability at elevated temperature (data not shown). A new reporter construct was therefore generated in which two copies of an SA-specific Affinex binder (2SA) were fused to Af.VP40-E02, giving 2SA-Af.VP40-E02. TSA was performed on these RDT-intended constructs so that the measured thermostability reflected the final form factor of each binder.

A high fluorescence baseline was observed for both Affinex.VP40 binder constructs at the lower end of the displayed range (30 °C) (**Fig 2A and B**). This was attributed to an intrinsic property of the Affinex scaffold, whose flat, aromatic-rich paratope binds SYPRO Orange dye in the folded state. The background fell to near zero as the temperature increased, consistent with dye release and quenching. A single, well-resolved unfolding transition was observed for the capture construct (CBD-Af.VP40-E01) at T_m_ = 81.1 ± 0.7 °C, whereas the bifunctional reporter construct (2SA-Af.VP40-E02) showed no detectable unfolding transition between 30 and 99 °C. Both exceeded the T_m_ of a commercial anti-VP40 polyclonal IgG (74.8 ± 0.2 °C) measured in parallel (**Fig 2C**). Assay performance was verified with a lysozyme reference, which gave a T_m_ of 69.5 ± 0.1 °C, consistent with its reported melting temperature (**S4 Fig**). Together, these data showed that the Affinex constructs were more thermostable than the antibody control, supporting their use as RDT reagents with improved heat tolerance.

**Figure 2.**
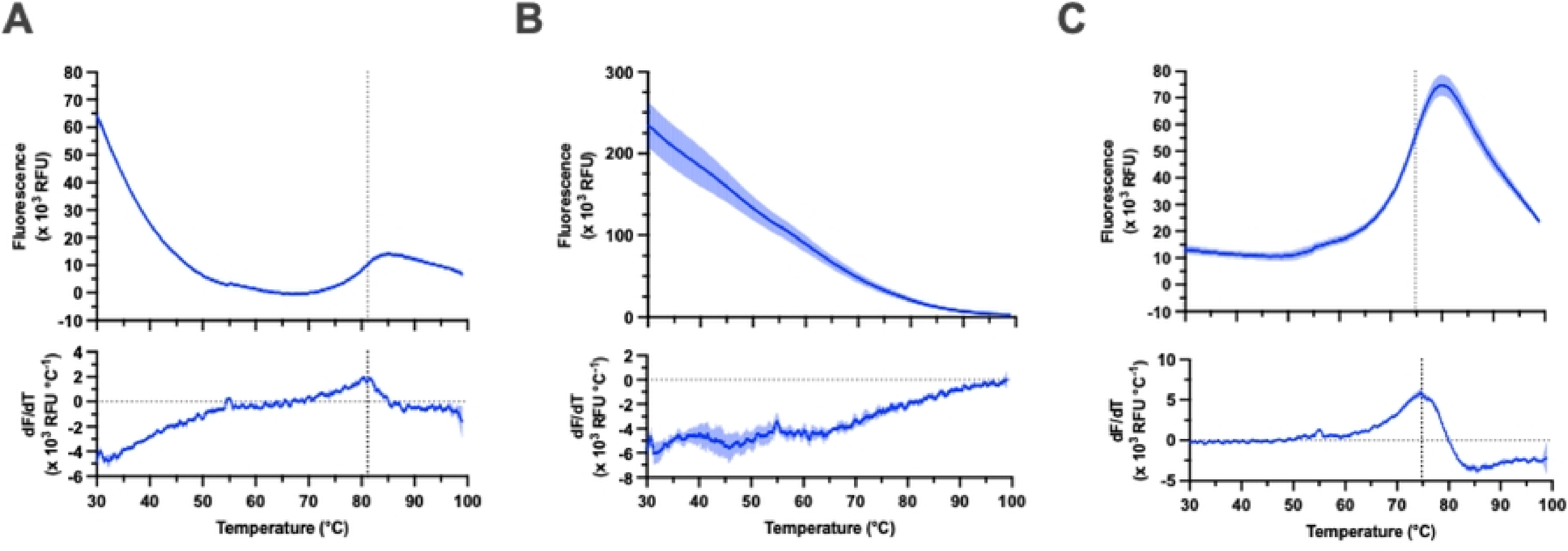
Thermostability of the Affinex.VP40 binder constructs by thermal shift assay (TSA). Raw fluorescence (top) and first-derivative dF/dT (bottom) versus temperature for (**A**) the capture construct CBD-Af.VP40-E01 (0.30 mg/mL), (**B**) the reporter construct 2SA-Af.VP40-E02 (0.30 mg/mL) and (**C**) an anti-VP40 polyclonal IgG (0.15 mg/mL). Melting temperatures (T_m_) are indicated; no unfolding transition was detected for 2SA-Af.VP40-E02 over the scanned range. Solid lines, mean of three replicate scans; shaded bands, SD. The lysozyme reference melting curve is shown in **S4 Fig**.

#### Affinex binder sensitivity and specificity

To assess the performance of the Affinex binders in an assay format, the pair was first evaluated in a plate-based assay to confirm formation of a full sandwich. CBD-Af.VP40-E01 was coated on the plate as the capture binder and 2SA-Af.VP40-E02 was used as the reporter binder.

Recombinant VP40 spiked into 5% BSA and into human plasma was used as the sample matrix. The limits of detection (LoD) were 0.076 nM (2.59 ng/mL) in 5% BSA and 0.68 nM (23 ng/mL) in human plasma (**Fig 3A and B**). As the RDT is intended for use with whole blood, the assay was subsequently performed in undiluted whole blood (**Fig 3C**) to evaluate binder compatibility with this matrix, which gave a clear dose–response curve with an LoD of 0.68 nM (23 ng/mL).

**Fig 3.**
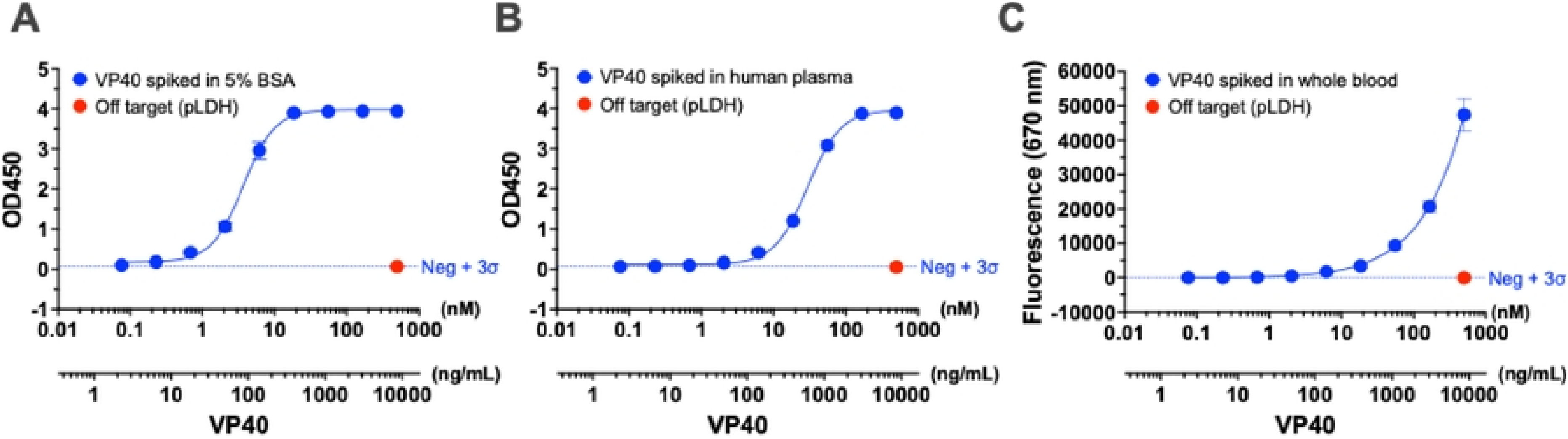
Affinex.VP40 plate-based assay detection of recombinant VP40. Dose–response for VP40 spiked into (**A**) 5% BSA, (**B**) human plasma and (**C**) undiluted whole blood. Signal was read as OD₄₅₀ in (**A**) and (**B**) and as fluorescence at 670 nm in (**C**). The off-target antigen (pLDH) is shown in red. Dotted line, limit of detection (mean blank + 3σ). Points, mean ± SD of three replicates.

In all three sample types, no signal above the limit of detection (mean blank + 3σ) was observed with the off-target antigen *Plasmodium* lactate dehydrogenase (pLDH), confirming assay specificity. Together, these results demonstrated high analytical sensitivity and specificity for the Affinex.VP40 binder pair and showed that the pair was compatible with different sample matrices, including human plasma and undiluted whole blood.

#### Detection of native ebolavirus VP40 with the Affinex.VP40 enzyme-linked absorbent assay

To confirm recognition of authentic viral antigen, culture supernatants from the four human-pathogenic ebolaviruses (EBOV, SUDV, BDBV and TAFV) were tested in the plate-based Affinex.VP40 enzyme-linked absorbent assay and interpolated to VP40 concentration (**Fig 4**). VP40 is a membrane-bound matrix protein, so the non-ionic detergent NP-40 was included in one of the test conditions to ensure the release of membrane-associated VP40 and its availability for capture. Both in the absence and in the presence of NP-40, VP40 was detected in a titer-dependent manner for all four species, demonstrating pan-ebolavirus reactivity consistent with the conserved epitope targeted by the binders (**S1 Fig**). NP-40 treatment increased the recoverable VP40 signal, most notably for EBOV (**Fig 4A**), indicating that detergent-mediated disruption of membrane-enveloped particles improved the exposure of VP40 and that the Affinex binders remained functional in the presence of detergent. Signals from BDBV and TAFV supernatants saturated the standard curve at ≥1 × 10⁵ PFU/mL (**Fig 4C and D**), whereas SUDV was detected at 1 × 10⁶ PFU/mL (**Fig 4B**).

**Fig 4.**
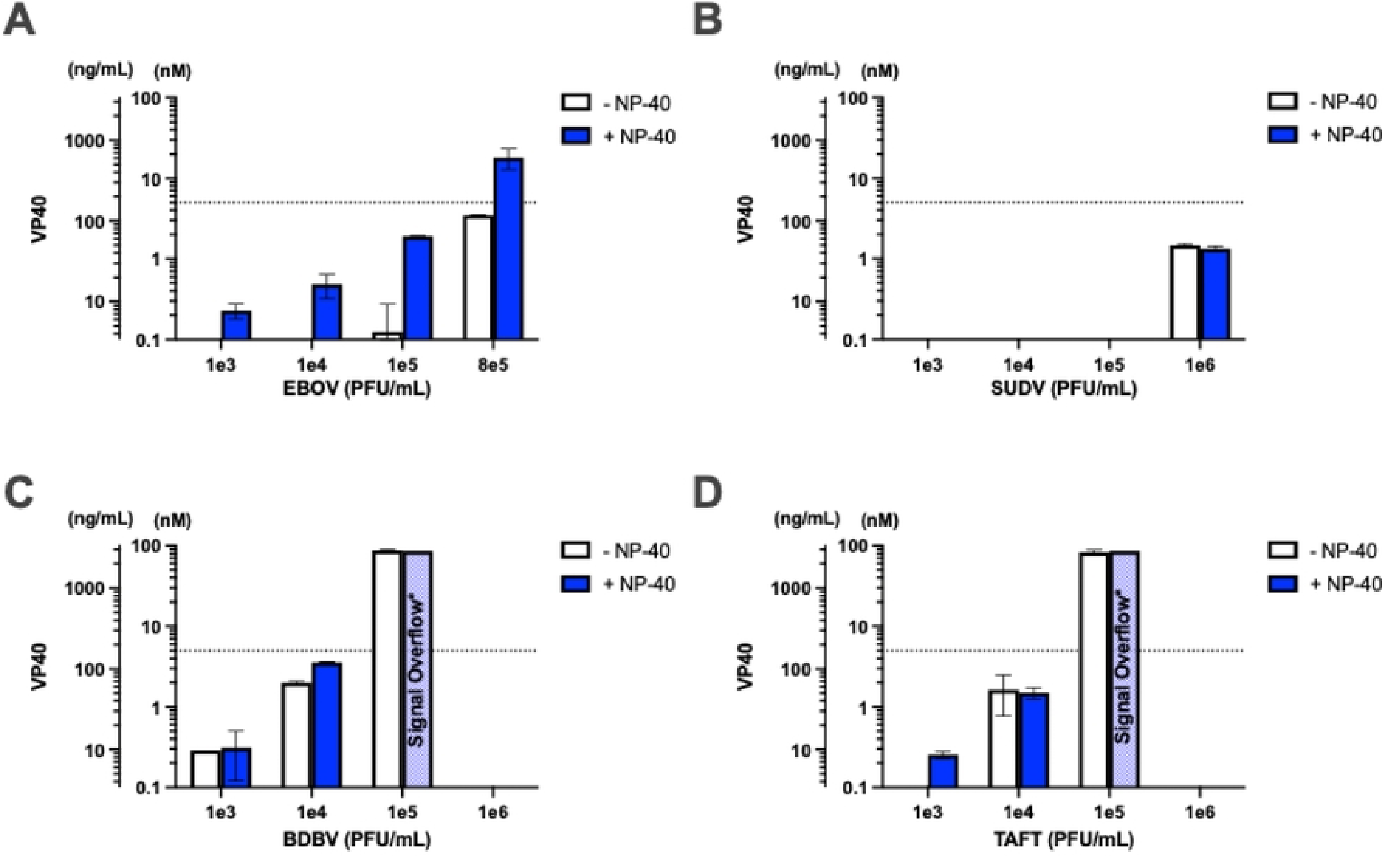
Affinex.VP40 enzyme-linked absorbent assay detection of native VP40 in ebolavirus culture supernatants. Back-calculated VP40 concentration from supernatants of (**A**) EBOV, (**B**) SUDV, (**C**) BDBV and (**D**) TAFV across the indicated viral titers (PFU/mL), assayed without (−NP-40, open bars) and with (+NP-40, filled bars) non-ionic detergent treatment. Bars, mean ± SD. “Signal overflow” denotes samples that exceeded the upper limit of quantification of the standard curve.

### Rapid Ebola test proof-of-concept

To demonstrate the feasibility of using the Affinex.VP40 binders in an RDT, a proof-of-concept test was built on a cellulose substrate. Cellulose was selected for RDT development for three reasons: (i) cost — it is more than 10-fold cheaper per unit area than nitrocellulose, the standard RDT substrate (**S1 Table**); (ii) ease of sourcing and manufacture — cellulose is the most abundant polymer available [15] and is readily manufactured, which de-risks the supply-chain shortages seen for nitrocellulose during the COVID-19 pandemic; and (iii) compatibility with unprocessed whole blood — whole blood can be applied to cellulose without prior processing, which simplifies the RDT workflow [16,17]. The Affinex binders were therefore engineered to be compatible with cellulose from the start of the design process.

A modified lateral flow format was used to construct the cellulose-based RDT (**S3 Fig**). The test was run with 20 µL of recombinant VP40 at a range of concentrations spiked into 5% human serum albumin (HSA). Each sample was incubated with reagent A (a reporting complex of 2SA-Af.VP40-E02 and SA-Luminicell670 dot) for 150 seconds. The mixture was then applied to the cellulose test cassette and incubated for a further 150 seconds. A 60 µL volume of wash solution was then applied and the signal was analyzed. The overall turnaround time was 6–8 minutes per run. The test signal increased with increasing VP40 concentration, with a statistically significant increment observed at 5 nM (170.5 ng/mL) VP40 relative to the 0 nM control (**Fig 5**). Together, these results indicated that Affinex binders can be integrated into a cellulose-based RDT format.

**Fig 5.**
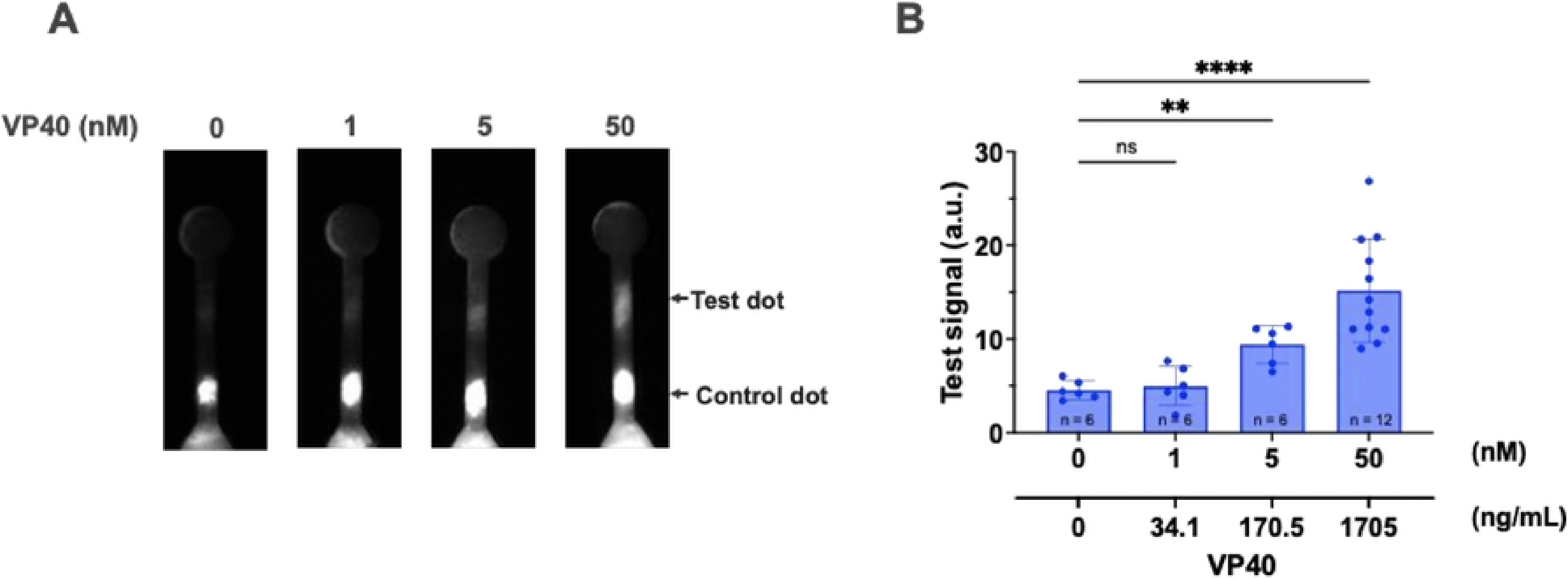
Proof-of-concept detection of VP40 with the Affinex.VP40 binders in a cellulose-based rapid diagnostic test. (**A**) Representative fluorescence images of test channels run with 0, 1, 5 and 50 nM recombinant VP40 spiked into 5% human serum albumin. (**B**) Background-corrected test signal at each VP40 concentration, shown in nM and in ng/mL. Bars, mean ± SD; points, individual channels. ns, not significant; ∗∗p < 0.01; ∗∗∗∗p < 0.0001 versus the 0 nM control by Brown-Forsythe and Welch ANOVA tests.

## Discussion

Engineered, matched-pair Affinex binders specific to VP40 were developed. The selected pair bound VP40 with high affinity, at sub-nanomolar K_d_ (**Fig 1**), and showed greater thermostability than a conventional antibody (**Fig 2**), indicating that Affinex binders could improve the stability of an RDT. In the plate-based sandwich assay, the pair gave a limit of detection (LoD) of 0.076 nM (2.59 ng/mL) in 5% BSA and 0.68 nM (23 ng/mL) in both human plasma and whole blood (**Fig 3**). The lower sensitivity in plasma and whole blood, which are more complex matrices than 5% BSA, was likely caused by their greater protein content, which partially blocked the assay. Although plasma and whole blood gave the same LoD, their titration curves showed distinct patterns. This difference was caused by the distinct reporting molecules used in the assay. HRP was used for plasma, while the fluorescent nanoparticle Luminicell670 dot was used for whole blood to avoid HRP reactivity with hemoglobin. HRP generated an amplified signal via an enzymatic reaction, which led to signal saturation at high antigen concentrations, while Luminicell670 dot generated a static signal that did not reach saturation. The thermostability data showed superior thermal tolerance of the Affinex binders compared with the antibody comparator, suggesting that they could be used to prolong the shelf life of an RDT. To confirm the thermostability of the Affinex binders once fully integrated into the RDT, accelerated stability testing of the assembled cassette will be performed in future work. Together, these data showed that the Affinex binders were sensitive and specific for VP40, were more thermostable than antibody, and were compatible with multiple sample matrices, including undiluted whole blood, making them suitable candidates for robust RDT development.

Results from cultured virus showed that the binder pair detected native VP40 across the four ebolavirus species that cause disease in humans (EBOV, SUDV, BDBV and TAFV; **Fig 4**), with improved sensitivity in the presence of NP-40, which was used to ensure the release of membrane-associated VP40. VP40 signals were detected at 1e6 PFU/mL for SUDV and at as low as 1e3 PFU/mL for BDBV, TAFV and EBOV in the presence of NP-40 (**Fig 4**); for BDBV, the signal was observed at 1e3 PFU/mL even in the absence of NP-40. These data may suggest that the assay has a preference for BDBV. However, no study has directly compared VP40 content between species or correlated VP40 with virus concentration. Therefore, the preference of the test for BDBV remains inconclusive.

Integration of the Affinex binders into a cellulose-based RDT was successfully demonstrated, with a significant signal detected at 5 nM (170.5 ng/mL) VP40 relative to the 0 nM control (**Fig 5**). Using the VP40 and viral concentration relationships established in **Fig 4**, 5 nM VP40 interpolated to 1.14e6 and 2.20e5 PFU/mL for EBOV, 3.45e6 and 3.78e6 PFU/mL for SUDV, 9.57e4 and 8.82e4 PFU/mL for BDBV, and 1.38e4 and 9.91e3 PFU/mL for TAFV, in the absence and presence of NP-40, respectively (**S2 Table**). With the exception of SUDV, these values fell within or below the viral loads reported in clinical samples, ∼1e6 – 1e8 RNA copies/mL [18–20], which is estimated to be ∼1e5 – 1e6 PFU/mL [18], suggesting that the test could detect the virus at clinically relevant levels or at an earlier stage of infection. For TAFV in particular, detection was interpolated to be possible at as low as 9.91e3 PFU/mL.

SUDV was the only species for which the interpolated detection threshold (3.45e6 and 3.78e6 PFU/mL) lay above the viral loads typically reported in clinical samples. A plausible explanation is that the amount of VP40 released per infectious unit is lower for SUDV than for the other species, so that a given titer corresponds to less available antigen; the absence of a detergent effect for SUDV (**Fig 4B**) is more consistent with limited antigen availability than with incomplete virion disruption. Quantification of VP40 content per infectious unit for each species would test this possibility.

The approved OraQuick Ebola rapid test (DEN190025) reported an LoD of 1.64e6 TCID_50_/mL for EBOV [21], which is estimated to be equivalent to ∼1.13e6 PFU/mL [22]. Depending on the species, the present study indicated better sensitivity, ∼9.91e3 – 2.20e5 PFU/mL for TAFV, BDBV and EBOV, particularly in the presence of NP-40 (**Fig 5** and **S2 Table**). The approved test, however, reported an LoD of 53 ng/mL for recombinant VP40, which is more sensitive than the 170.5 ng/mL (5 nM) at which significant VP40 detection was observed in our RDT format (**Fig 5**). We speculate that this mainly reflects the different sensitivities of the reagents used, in that a less sensitive reagent requires a higher viral load to generate a detectable VP40 signal. This comparison is indicative rather than direct, however, as the sample matrices used in the two tests are different: the approved test uses whole blood, whereas 5% human serum albumin was used in the RDT format of this study. Further studies are required.

The scope of this proof-of-concept study defines the work that follows. The current form factor of the cellulose-based RDT showed a coefficient of variation (CV) of ∼20%, and further optimization is ongoing to reduce this value. The RDT proof-of-concept was performed with recombinant VP40 spiked into 5% HSA rather than with whole blood or with virus-containing material, so the RDT sensitivities reported here are analytical rather than clinical. The viral load equivalents in **S2 Table** were obtained by interpolation from the VP40-to-titer relationship measured in cultured supernatants; this relationship may not hold in patient blood, in which VP40 may be partly complexed, degraded, or present as free protein independent of infectious particles, so these values should be regarded as indicative rather than as a limit of detection in clinical material. Evaluation in whole blood and, ultimately, in clinical specimens is the next step.

The RDT developed here is designed to be field-deployable and is intended to address the gaps in currently available Ebola RDTs, namely their limited sensitivity and poor thermostability. Current Ebola RDTs are deployed as triage and rule-in tools at the point of care, with molecular confirmation by RT-PCR or GeneXpert retained for definitive diagnosis and for ruling out infection, and none of them reaches the ≥99% sensitivity set out in the WHO target product profile [5,6]. By improving reagent sensitivity and thermostability, the Affinex-based test addresses the two characteristics that most limit the usefulness of RDTs in that role.

## Conclusion

Altogether, we report thermostable Affinex binders with high sensitivity and specificity for VP40. The binder pair detected VP40 across the ebolavirus species that cause disease in humans — EBOV, SUDV, BDBV and TAFV — with the highest sensitivity observed for BDBV and TAFV. The binders were successfully integrated into a cellulose-based RDT, with an interpolated sensitivity of ∼1e4 – 2e5 PFU/mL for TAFV, BDBV and EBOV, approximately one to two orders of magnitude below the viral loads reported in clinical samples (∼1e5 – 1e6 PFU/mL) and below the limit of detection of the approved test (∼1.13e6 PFU/mL). These findings demonstrate the feasibility of an Affinex-based RDT for Ebola detection and define the optimization work needed to take the test forward into product development.

## Acknowledgments

We thank Dr. Thomas G. Ksiazek for providing the virus strains.

## Supporting information

**S1 Fig. Multiple sequence alignment of ebolavirus VP40**. Clustal Omega alignment of the VP40 Asn31–Lys326 region from the four human-pathogenic ebolaviruses (EBOV, SUDV, BDBV, TAFV), rendered with ESPript (https://espript.ibcp.fr/ESPript/cgi-bin/ESPript.cgi). Strictly conserved residues are shown white-on-red; conservatively substituted residues are in red text within blue boxes. Secondary-structure elements above the alignment are from the EBOV VP40 crystal structure (PDB 7JZJ). Over this region the four species share ∼75% identical positions (79–91% pairwise identity).

**S2 Fig. SDS-PAGE of the purified recombinant proteins used in this study.** Coomassie-stained SDS-PAGE of, from left to right, the biotinylatable reporter constructs BAMBP-Af.VP40-E01 and BAMBP-Af.VP40-E02; the capture construct Af.VP40-E01-CBD and the bifunctional reporter construct 2SA-Af.VP40-E02; the recombinant EBOV VP40 antigen; and the Affinex control binder 2SA-CBD. Arrows indicate the target protein in each lane. Molecular weight markers (kDa) are shown to the left of each gel.

**S3 Fig. Construction of the cellulose-based Ebola rapid diagnostic test (RDT).** (**A**) Isometric view of the assembled cassette, showing the different parts of the cassette construction. The plane marked “cross section” indicates the view shown in (**B**). (**B**) Cross-section through the cassette, showing the layer order: blotting paper at the base, the spacer formed by black PET and polycarbonate laminated with adhesive transfer tape, the cellulose test channel and waste pad, the glass fiber loading pad over the proximal end of the test channel, and the transparent adhesive cover sealing the assembly. Images are not drawn to scale.

**S4 Fig. Thermal shift assay of the lysozyme reference.** Raw fluorescence (top) and the first derivative dF/dT (bottom) versus temperature for hen egg-white lysozyme (0.30 mg/mL) in PBS with SYPRO Orange, scanned from 25 to 99 °C at 1.2 °C/min on a QuantStudio 3 instrument. Plot begins at 30 °C. Solid line, mean of three replicate scans; shaded band, SD. Dotted vertical line, the melting temperature taken as the peak of the dF/dT curve (T_m_ = 69.5 ± 0.1 °C), which is consistent with the expected value for lysozyme and validates the thermal shift assay used in **Figure 2**.

**S1 Table. Membrane price comparison.**

**S2 Table. Interpolation of virus concentration at 5 nM.**

